# A middle ear pneumococcal isolate with a truncated *amiE* exhibits reduced *in vivo* fitness and distinct responses to bacterial co-infection

**DOI:** 10.64898/2026.12.16.774706

**Authors:** Kate P. Whyte, Carla R. Gallasch, Jack W. R. Basso, Kimberley T. McLean, Rachel W. Y. Chin, Mark van der Linden, Anna E. Sheppard, James C. Paton, Erin B. Brazel

## Abstract

Ear infections can cause significant pain and in chronic cases, lead to years of antibiotic treatment, multiple surgeries, and ultimately hearing loss that can contribute to developmental delays. *Streptococcus pneumoniae* resides in the nasopharynx but can spread to the middle ear. However, the mechanisms driving this transition and the survival of pneumococcus in this site remain unclear. Here, we examined a patient-matched pair of *S. pneumoniae* serotype 3, ST180, GPSC12 clinical isolates. One pneumococcal isolate was obtained from the nasopharynx (Nose_SN37507) and another from the middle ear fluid (Ear_SN37506). We performed whole-genome sequencing and identified a putative loss-of-function mutation in the *amiE* gene of the Ear_SN37506 isolate, which encodes a component of the Ami-AliA/AliB oligopeptide importer. Compared with Nose_SN37507, Ear_SN37506 had reduced tolerance to amino acid deprivation and increased resistance to synthetic inhibitory peptides *in vitro*. The Ear_SN37506 isolate was also associated with reduced bacterial fitness in murine infection models. Previous studies have linked the Ami-AliA/AliB transporter with reduced susceptibility to oligopeptide-mediated inhibition by other bacteria. Here, we observed that co-infection with non-typeable *Haemophilus influenzae* (NTHi) or *Moraxella catarrhalis* (MCat) did not significantly alter the fitness of the Nose_SN37507 isolate in the murine lung. However, the Ear_SN37506 isolate displayed different responses to MCat and NTHi co-infection in this site. Together, these findings suggest that loss of AmiE function is associated with impaired pneumococcal fitness across multiple host niches, including the lungs, nasopharynx, and brain, with fitness in the lung associated with distinct changes in response to NTHi and MCat co-infection.

## INTRODUCTION

*Streptococcus pneumoniae* is an opportunistic coloniser of the human upper respiratory tract (URT) that can disseminate to other host sites such as the middle ear, lungs, blood, and brain to cause a broad range of infections that span from localised (e.g. otitis media) to life-threatening and invasive (e.g. pneumonia, bacteraemia, or meningitis). Otitis media affects over 650,000 Australian children each year. Approximately 80% of children will experience otitis media before the age of three (*1, 2*) and during these first three years of life, repeated cases of otitis media and its associated hearing loss have been linked with developmental delays (*3, 4*).

Bacterial otitis media generally arises due to the transit of opportunistic flora of the complex local microbial ecosystem of the paediatric nasopharynx into the middle ear. The predominant bacterial species associated with otitis media are *S. pneumoniae,* non-typeable *Haemophilus influenzae* (NTHi), and *Moraxella catarrhalis* (*5, 6*). Factors such as viral infection or impaired host defences can enable these bacteria to migrate through the Eustachian tube into the middle ear space, triggering fluid build-up, inflammation and infection (*1*). The epidemiology of otitis media has changed following the introduction of pneumococcal conjugate vaccines (PCVs), with studies reporting a shift in the causative otopathogens towards non-vaccine serotypes and other bacteria (*7*). Individual studies report a vast range of incidence rates for the bacterial causes of otitis media (*8–13*). However the burden of otitis media remains substantial, with a global analysis indicating a 15.97% increase in cases between 1990 and 2021 (*14*).

Importantly, multiple species of bacteria can frequently be detected concurrently within the middle ear. In a 2012 study of middle-ear effusions collected from 207 children undergoing tympanostomy tube placement, 30% of samples contained two to four bacterial species detected by PCR, including *H. influenzae, S. pneumoniae, Alloiococcus otitidis* and *M. catarrhalis* (*15*). Polymicrobial otitis media has been associated with increased disease severity, enhanced bacterial persistence, reduced antibiotic efficacy and a greater likelihood of recurrent disease, requiring surgical intervention (*16, 17*). Regarding the pneumococcus, strains classed as serotype 3 are of particular concern due to their greater capsule polysaccharide production and associated risk of more severe disease (*18, 19*). Despite inclusion in several PCVs, control of disease caused by serotype 3 has been limited, likely due to its capsule release (*19*). Consequently, serotype 3 accounts for an increasing proportion of pneumococcal disease following PCV introduction and remains an important cause of pneumococcal disease in the post-vaccine era (*20–22*).

The mechanisms governing pneumococcal disease progression, niche preference and bacterial colonisation are not yet fully understood. In the host environment, resident bacteria are required to compete for limited nutrients and ecological space (*23*). Thus, factors that influence nutrient acquisition, metabolic fitness, and interspecies interactions have the potential to contribute to pneumococcal persistence and competitive fitness during colonisation and infection. The Ami-AliA/AliB oligopeptide permease has been proposed as one mechanism by which *S. pneumoniae* detects and responds to its surrounding microbial environment. The Ami-AliA/AliB ABC transporter consists of three oligopeptide-binding membrane-bound lipoproteins, called AmiA, AliA and AliB (*24*), two transmembrane proteins, AmiC and AmiD, and two ATPases, the ABC proteins AmiE and AmiF (*25*). In addition to supporting nutrient acquisition as the sole oligopeptide transporter of the pneumococcus, the Ami-AliA/AliB system contributes to nasopharyngeal colonisation (*26*). AmiA, AliA and AliB have been shown to bind peptides corresponding to ribosomal proteins found across several bacterial genera, including *Moraxella, Haemophilus and Klebsiella* (*27*). More recently, several peptides released by *K. pneumoniae* were shown to bind AmiA, AliA and AliB and subsequently be imported into pneumococcal cells through the Ami-AliA/AliB permease. Peptide uptake also altered the expression of genes involved in amino acid metabolism and transport and suppressed the growth of pneumococcal isolates (*28*).

In the current study we examined a pair of *S. pneumoniae* serotype 3 isolates from a child with an ear infection. One isolate was collected from the middle ear fluid (Ear_SN37506) and the other from the nasopharynx (Nose_SN37507). We identified a polymorphism in the Ear_SN37506 *amiE* gene and showed that this strain displayed an increased susceptibility to amino acid deprivation. We further demonstrated that Ear_SN37506, which harbours the disrupted *amiE* gene, exhibited increased tolerance to inhibitory bacterial peptides *in vitro* and reduced fitness *in vivo*, and highlight potential contrasting effects of NTHi and *M. catarrhalis* co-infection on lung bacterial burdens.

## MATERIALS AND METHODS

### Bacterial strains and growth conditions

The *S. pneumoniae* serotype 3 clinical isolates used in this study were collected as part of a broader epidemiological cross-sectional study examining the middle ear fluids and nasopharyngeal swabs of children with spontaneously perforated otitis media (*8, 29*). Written informed consent from children’s legal guardians was obtained prior to the collection of samples, following the human experimentation guidelines of Good Clinical Practice, the German Drug Act, and the Declaration of Helsinki/Hong Kong. Approval for the sample collection was obtained from the local ethics committee of the University of Münster, Germany (0887X1-4454). Pneumococcal strains were preserved as stocks in Todd Hewitt Broth supplemented with 5% yeast (THY) and 20% glycerol. Cells were routinely grown on Columbia agar base (Oxoid) supplemented with 5% defibrinated horse blood (Australian Ethical Biologicals) and incubated at 37 °C, 5% CO_2_ for 16-20 hours. Strain growth for animal challenge experiments along with preparations for genomic DNA (gDNA) extraction was performed as previously described (*30*).

An ampicillin resistant derivative of previously reported *Moraxella catarrhalis* strain CCRI-195ME (*31*), CCRI-195ME_AmpR, was generated by passage on increasing concentrations of chocolate agar supplemented with up to 10 µg/mL ampicillin. Successful clones were heat-lysed and resultant DNA re-transformed into the parental strain and selected on the basis of ampicillin resistance to reduce background variation. A spectinomycin resistant derivative of NTHi 86-028NP (*32*)(NTHi 86-028NP_SpecR) was also used for co-infection studies. Routine culture of CCRI-195ME_AmpR and NTHi 86-028NP_SpecR was performed on chocolate agar prepared using Columbia agar base (Oxoid) supplemented with heat-lysed 5% (vol/vol) defibrinated horse blood. NTHi 86-028NP_SpecR plates were incubated at 37 °C, 5% CO_2_ for ∼24 hours, and CCRI-195ME_AmpR under the same conditions for 18-20 hours. Liquid culture and preparations of murine challenge stocks were performed in heart infusion broth (Oxoid) prepared as per the manufacturer’s instructions, with the exception of the inclusion of β-Nicotinamide adenine dinucleotide (β-NAD) (2 µg/mL) and Hemin (10 µg/mL) to support NTHi 86-028NP_SpecR growth. Both strain cultures were incubated shaking at 37 °C and 220 rpm, concentrated in SB and stored as aliquots at -80 °C until use in animal studies. The CFU of the bacterial murine challenge stocks were confirmed prior to murine inoculation and retrospectively assessed on the day of murine challenge by serial dilution and plating on blood or chocolate agar plates.

### Cell surface hydrophobicity studies

Cell surface hydrophobicity was assessed by Bacterial Adhesion to Hydrocarbon (BATH), and assays were performed as previously described (*33*). Briefly, Ear_SN37506, Nose_SN37507, the previously reported 180/15 strain (*34*) and an unencapsulated Rx1 strain, were cultured in CDM + 0.5% glucose until mid-log. Cultures were pelleted and resuspended in PUM buffer (pH to 7.1) to an OD = 1. Hexadecane was added to 1 mL of the OD=1 bacterial resuspensions, vortexed vigorously for 1 minute and left to stand at room temperature for 15 minutes at which point 200 µL of the aqueous phase was removed to measure optical density (OD_600_) in a SpectroSTAR Omega spectrophotometer (BMG Labtech). OD_600_ readings were prior to, and following hexadecane treatment. The hydrophobicity index was calculated with the following equation: (OD_initial_ − OD_final_/OD_initial_) × 100.

### Murine infection models

All animal experiments were approved by the University of Adelaide Animal Ethics Committee (Approval numbers S-2022-029 and S-2025-008) or the Adelaide University Animal Ethics Committee (Approval number S-2026-0694). For 24-hour pathogenesis studies, groups of seven female outbred 4- to 6-week-old Swiss (CD-1) mice were anesthetised by intraperitoneal injection (10 µL/g body weight) of a solution comprising 0.8 mg/mL xylazine and 8 mg/mL ketamine. Mice were intranasally challenged with ∼1 × 10^7^ colony forming units (CFU) of bacteria in a total of 50 µL serum broth, as previously described (*35*). For 2- and 3-day clearance studies, groups of six or seven mice were intranasally challenged under physical restraint with ∼1 × 10^7^ CFU in a total of 10 µL. For 24-hour co-infection murine models of *S. pneumoniae* and *M. catarrhalis* or non-typeable *H. influenzae*, mice were anesthetised by intraperitoneal injection as described above, and groups of seven mice were intranasally challenged with 50 µl of the mixed doses. Inocula were prepared by combining ∼1 × 10^6^ CFU of either Ear_SN37506 or Nose_SN37507 with ∼1 × 10^6^ CFU *M. catarrhalis* CCRI-195ME_AmpR or ∼1 × 10^6^ CFU NTHi 86-028NP_SpecR, or an equivalent volume of serum broth for pneumococcus-only groups. Challenge doses for all studies were retrospectively confirmed by serial dilution and plating on blood or chocolate agar. At the designated experimental endpoint, mice were euthanised by CO_2_ asphyxiation and the blood, lungs, brain, and nose were harvested. In the case of the 2- and 3-day experiments, the blood, lungs, brain, nose and ears were harvested. Tissues were disrupted by homogenisation in a Precellys tissue homogeniser in 1 mL 1× PBS and pneumococci were enumerated by serial dilution and spot plating on blood agar plates containing 10 µg/mL gentamicin, as previously described (*36*). Co-infection study samples were additionally plated on 100 µg/mL spectinomycin-supplemented chocolate blood agar plates to assess NTHi CFU or 8 µg/mL ampicillin-supplemented chocolate blood agar plates to assess *M. catarrhalis* CFU.

### Growth assays

Growth assays were performed in 96-well flat bottom microtiter plates (Costar). For serum broth growth assays, strains were cultured overnight on blood agar as described above and then inoculated into nutrient broth supplemented with 20% horse serum (serum broth; SB) at a starting OD_600_ of 0.05. The OD_600_ was measured in a SpectroSTAR Omega spectrophotometer (BMG Labtech) at 37 °C, 5% CO_2_ every 30 minutes over a 10 hr period. Amino acid restriction assays were performed in chemically defined medium (CDM) with varying proportions of the pre-prepared amino acid mix (either 100%, 25%, 12.5% or 0%) and 0.5% glucose as previously described (*30*). The OD_600_ was measured in a SpectroSTAR Omega spectrophotometer (BMG Labtech) at 37 °C 50% CO_2_ every 30 minutes over a 20 hr period. Assays were performed in biological triplicate with three technical replicates. Growth analyses of CCRI-195ME and CCRI-195ME_AmpR was performed in heart infusion broth at 37 °C, 220 rpm shaking, with OD_600_ measured every 30 minutes for 24 hours in a BMG SpectroStar Nano. Growth of 86-028NP and 86-028NP_SpecR was assessed in soytone media as previously described (*37*) supplemented with 10 µg/mL hemin and 2 µg/mL β-NAD incubated at 37 °C with 500 rpm shaking, and measurements of OD_600_ every 10 minutes for >16 hours in a BMG SpectroStar Nano.

### Pneumococcal whole-genome sequencing, assembly and variant analysis

Genomic DNA (gDNA) extractions were performed by gravity flow using the Qiagen Genomic-tip 100/G kit and genomic buffers set (Qiagen). The same gDNA preparations were used for both Oxford Nanopore (ONT) sequencing and Illumina sequencing, as previously described in (*30*). Genome assembly was completed with Hybracter (version 0.6.0) (*38*). The Hybracter-hybrid workflow was used, taking both Nanopore and Illumina fastq files as input. Genomes were annotated using Bakta (v1.9.1, default parameters) and its pre-configured database (*39*). Variant calling between Ear_SN37506 and Nose_SN37507 was performed using Snippy (v4.6.0, default parameters) (*40*) with the hybrid assembly of Ear_SN37506 as the reference and the Illumina fastq reads of Nose_SN37507 as input. Variant calling was also performed with the Illumina reads of Ear_SN37506 against the Ear_SN37506 reference as a negative control. The outputted vcf file was mapped to gene names with Bedtools intersect using both -wa and -wb flags (v2.31.0) (*41*). For phage assessment, the 34,122 bp ϕOXC141 sequence as described in (*42*) was obtained from the *S. pneumoniae* OXC141 complete genome (accession number. FQ312027) and confirmed to be located between the *ccnCL* and *ccnCR* genes as previously described in (*42*). Blastn (NCBI BLAST+, v14.0) was used to identify conservation. Global Pneumococcal Sequence Cluster (GPSC) was determined using the clustering tool PopPUNK and its GPS designation database (v8) (*43*).

### Hydrogen peroxide sensitivity assay

Strain sensitivity to hydrogen peroxide was assessed as previously described in (*44*). Briefly, bacteria were cultured to mid-log phase and resuspended to an OD_600_ = 0.2. Duplicate 100 μL aliquots were then added to 100 μL of Todd Hewitt Broth 5% yeast (THY) or 100 μL of the same medium but containing 40 mM H_2_O_2_ that had been diluted from a 30% (9.8 M) stock solution in a 96-well plate. The final peroxide concentration in each well was 20 mM. Plates were incubated at 37 °C for 30 minutes. After incubation, 1 µL of ≥30,000 units/mg (∼16 mg/mL solution) bovine liver catalase (Sigma-Aldrich, C3155), corresponding to ≥480 units, was added to all wells to detoxify the hydrogen peroxide. Serial dilutions from each well were performed into cold serum broth and spotted on blood agar plates. Percent survival was calculated by dividing the CFU of cultures following H_2_O_2_ exposure by the CFU of the control well without H_2_O_2_. Data is representative of three independent experiments, performed in technical duplicate.

### Inhibitory peptide assay

Lyophilized peptide ligands of AmiA (AKTIKITQTR) and AliB (AIQSEKARKHN) with ≥95% purity were synthesised by Genscript. Ear_SN37506 and Nose_SN37507 were cultured to mid log in CDM + 0.5% glucose and resuspended to an OD_600_ = 0.4. Peptides were prepared in 10 mg/mL stocks and serially diluted in tubes with CDM + 0.5% glucose along with a PBS only comparison. Conditions were performed in technical duplicate, with each tube containing 50 µL peptide solution (or plain media for negative control) and 50 µL of OD_600_ = 0.4 bacteria. Tubes were then incubated at 37 °C for 2 hrs. At T=0 hrs and T=2 hrs, 20 µLs from each sample was serially diluted and spot plated onto plain blood agar to enumerate CFU/mL prior to and post peptide exposure. Data is representative of three independent experiments. Significance was calculated by unpaired *t*-test where *P* values less than 0.05 were deemed statistically significant.

## RESULTS

### Patient-matched nasopharyngeal and ear isolates, Nose_SN37507 and Ear_SN37506, exhibit distinct infection phenotypes

Large heterogeneity exists between pneumococcal strains, even within the same serotype, sequence type and GPSC (*34*). In order to characterise differences between strains based upon host isolation site, we focused here on patient-matched ear and nasopharyngeal clinical isolates, Ear_SN37506 and Nose_SN37507 (**Table 1)**. As previously described, Ear_SN37506 was collected from the middle ear fluid of a paediatric patient diagnosed with otitis media, and Nose_SN37507 was collected from the same patient, but from the site of pneumococcal colonisation, the nasopharynx (*8, 29*). In addition to *S. pneumoniae*, these samples were evaluated for the presence of *Streptococcus pyogenes*, *Moraxella catarrhalis*, and *Haemophilus influenzae*. *M. catarrhalis* was also identified in the middle ear effusion sample from this patient. Initial strain characterisation by the Reference Laboratory for Streptococci, University Hospital Rheinisch-Westfälische Technische Hochschule (RWTH) Aachen revealed that the pneumococcal isolates were serotype 3, ST180 (**Table 1**), and that Ear_SN37506 and Nose_SN37507 displayed similar antibiotic sensitivity profiles in the susceptible range (*45*) (**Supplementary Table 1**).

**Table 1.** Metadata for Serotype 3 clinical isolates used in this study. Isolates were provided by the Reference Laboratory for Streptococci, University Hospital Rheinisch-Westfälische Technische Hochschule (RWTH) Aachen.

| **Sequential number** | 37506 | 37507 |
|---|---|---|
| **Year Of Isolation** | 2009 | 2009 |
| **Material** | Middle ear fluid | Nasopharyngeal swab |
| **Patient Diagnosis** | Otitis media | Otitis media |
| **Age In Years** | 1 | 1 |
| **Serotype** | 3 | 3 |
| ***Spn* MLST** | 180 | 180 |
| **GPSC** | 12 | 12 |
| **Comments** | Isolated with *Moraxella catarrhalis* | - |

We sought to determine whether the infection phenotype differed between Nose_SN37507 and Ear_SN37506. Firstly, growth of the two strains in serum broth (SB) media was assessed. This revealed that the strains displayed comparable growth kinetics, although a slight reduction and greater variation was noted for Ear_SN37506 **(Figure 1A).** As capsule plays a well-established role during pneumococcal pathogenesis (*46–49*), we evaluated cell surface hydrophobicity as an estimate of capsule production for each of these isolates, as well as control strains Rx1 (unencapsulated) and 180/15 (serotype 3) **(Figure 1B)**. There was no significant difference between the cell surface hydrophobicity of Nose_SN37507, Ear_SN37506, and a previously described serotype 3 isolate, 180/15 (*50*), suggesting that these strains are unlikely to display substantial differences in capsule production **(Figure 1B)**.

**Figure 1.**
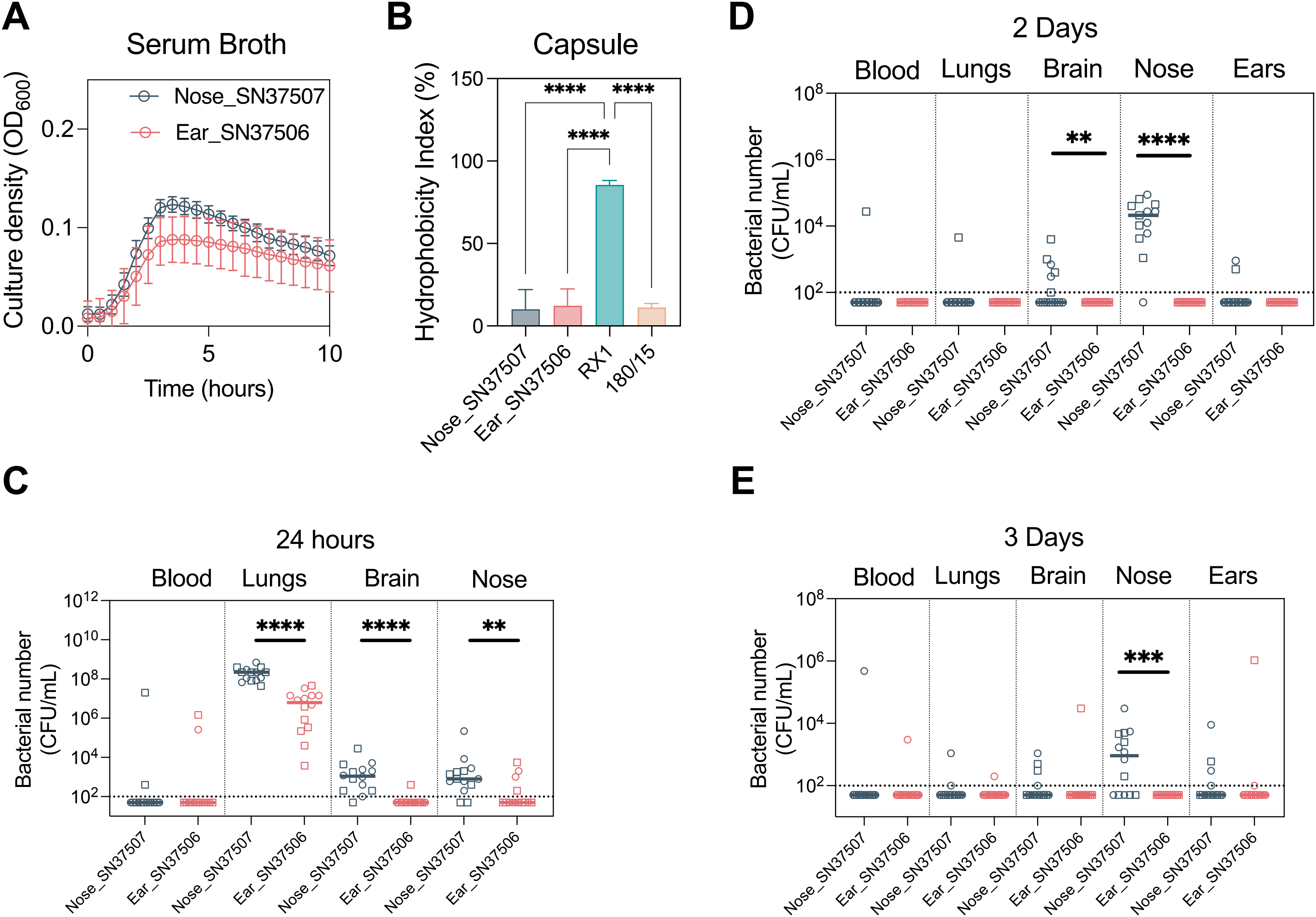
Patient-matched middle ear (Ear_SN37506) and nasopharyngeal (Nose_SN37507) isolates exhibit distinct infection phenotypes in mice. Prior to murine infection and colonisation studies, Ear_SN37506 and Nose_SN37507 strains were prepared in Serum broth, and their growth dynamics in this medium were determined by measurements of the Optical Density at 600 nm (OD_600_) every 30 minutes, with the mean ± SD from three independent experiments **(A)**. Cell surface hydrophobicity of Ear_SN37506 and Nose_SN37507, an unencapsulated Rx1 strain, and serotype 3 strain 180/15 (*34*) (**B**). Cell surface hydrophobicity data is presented as the mean + SD of three independent experiments and statistical significance was calculated by Ordinary one-way ANOVA where **** represents *P<*0.0001. (**C)** Groups (n=7) female Swiss mice were intranasally challenged with approximately ∼1×10^7^ CFU bacteria in a volume of 50 µL and at 24 hrs post challenge, pneumococci were enumerated from the blood, lungs, brain and nose of mice. Groups (n=7) female Swiss mice were intranasally challenged with approximately 1×10^7^ CFU bacteria in 10 µL under physical restraint, and two days post challenge **(D)**, and three days post challenge **(E)** mice were euthanized, and pneumococci were enumerated from the blood, lungs, brain nose and ears of mice. One mouse in the Nose_SN37507 day two group **(D)** reached a higher clinical score and was humanely euthanised in accordance with the animal ethics approval prior to the experimental endpoint at 48 hours post-challenge. Data presented in **C, D** and **E,** is representative of two independent experiments where circles indicate data points from the first experiment, and squares indicate the second experiment, with the median from the pooled data across both experiments presented as a line. The faint dotted line indicates the limit of detection (100 CFU/mL), and where no bacteria were recovered a value of 50% of the limit of detection was assigned. Data was log-transformed and significance between isolates in **C, D and E** was determined by Mann-Whitney *U* test, *P*-values were summarised, where *P <* 0.05 (*), < 0.01 (**), <0.001 (***), <0.0001 (****).

We cultured these strains in serum broth to mid-logarithmic phase and then assessed infection in a murine intranasal model. The Ear_SN37506 strain displayed significantly lower bacterial burden compared with Nose_SN37507 in the lungs (*P* < 0.0001), brain (*P* < 0.0001), and nose (*P =* 0.0075) of mice (**Figure 1C**). We next examined whether this difference was maintained in a murine colonisation model. Mice were intranasally challenged with approximately 1×10^7^ CFU of either strain in 10 µL under physical restraint to promote nasal colonisation. At two days following intranasal challenge, only Nose_SN37507 colonised consistently, with a median burden of approximately 2.1 × 10^4^ CFU/mL. Nose_SN37507 was also recovered from the brains of approximately 40% of animals (**Figure 1D**), whereas Ear_SN37506 remained below the limit of detection in both tissues. By day three, the Nose_SN37507 bacterial burdens appeared to be declining, with only approximately 30% of animals possessing bacteria in the brain, and a median CFU/mL of approximately 1×10^3^ in the nose compared with day two. One mouse in the Nose_SN37507 day two group (**Figure 1D**) reached a high clinical score and so was euthanised in accordance with the animal ethics procedures prior to the experimental endpoint at 48 hours post-challenge, and therefore only 13 mice were included in this cohort. In contrast, no bacteria were detected in mice challenged with Ear_SN37506 at two days post-challenge. By day three, Ear_SN37506 was only recovered from two mice. One mouse from the first experiment had detectable bacteria in the blood, lungs and ears, and one from the second experiment had detectable bacteria in the brain and ears (**Figure 1E**). Interestingly, the latter mouse displayed a high middle ear bacterial burden (∼10^6^ CFU/mL). Overall, the Nose_SN37507 strain exhibited a greater capacity than Ear_SN37506 to colonise multiple niches in mice.

### Whole-genome sequencing and variant analysis identified two genetic differences between the patient-matched isolates

With a marked difference in infection profiles between the within-patient isolates, we sought to determine the genomic features that may account for the reduced *in vivo* fitness of Ear_SN37506. Fully closed, whole-genome assemblies of the Ear_SN37506 and Nose_SN37507 strains were generated using Oxford Nanopore and Illumina sequencing technologies. Using these assemblies, we classified both the serotype 3 strains as GPSC12. Variant analyses revealed two genomic differences between Ear_SN37506 and Nose_SN37507 (**Table 2).** Ear_SN37506 possessed a G->A single nucleotide polymorphism (SNP) at nucleotide position 359 of *ritR* that led to a glycine (G) to aspartic acid (D) change at amino acid position 120/230 (**Figure 2A; Supplementary Figure 1; Supplementary Figure 2**). A single nucleotide deletion at position 523 of *amiE* was also identified in Ear_SN37506. This deletion generated a frameshift at AmiE residue 175/355, representing a significant truncation (**Figure 3A)**. The corresponding nucleotide **(Supplementary Figure 3**) and amino acid **(Supplementary Figure 4**) sequences are shown. Additionally, an ∼34kb prophage was identified only in Ear_SN37506 downstream of *purA*. A blastn search revealed that this phage shared 99.988% sequence identity with known *Streptococcus* phage ϕOXC141, a temperate bacteriophage particularly common amongst serotype 3 strains that has previously been linked to genetic competence defects due to its insertion and disruption of key competence genes (*42*). This phage was identified to be integrated at the attBOXC site found within the *ccnC* gene, which has previously been reported for this prophage. With no direct links between this prophage and fitness during infection reported to date, we sought to evaluate the potential phenotypic impacts of the *ritR* SNP and *amiE* deletion.

**Figure 2.**
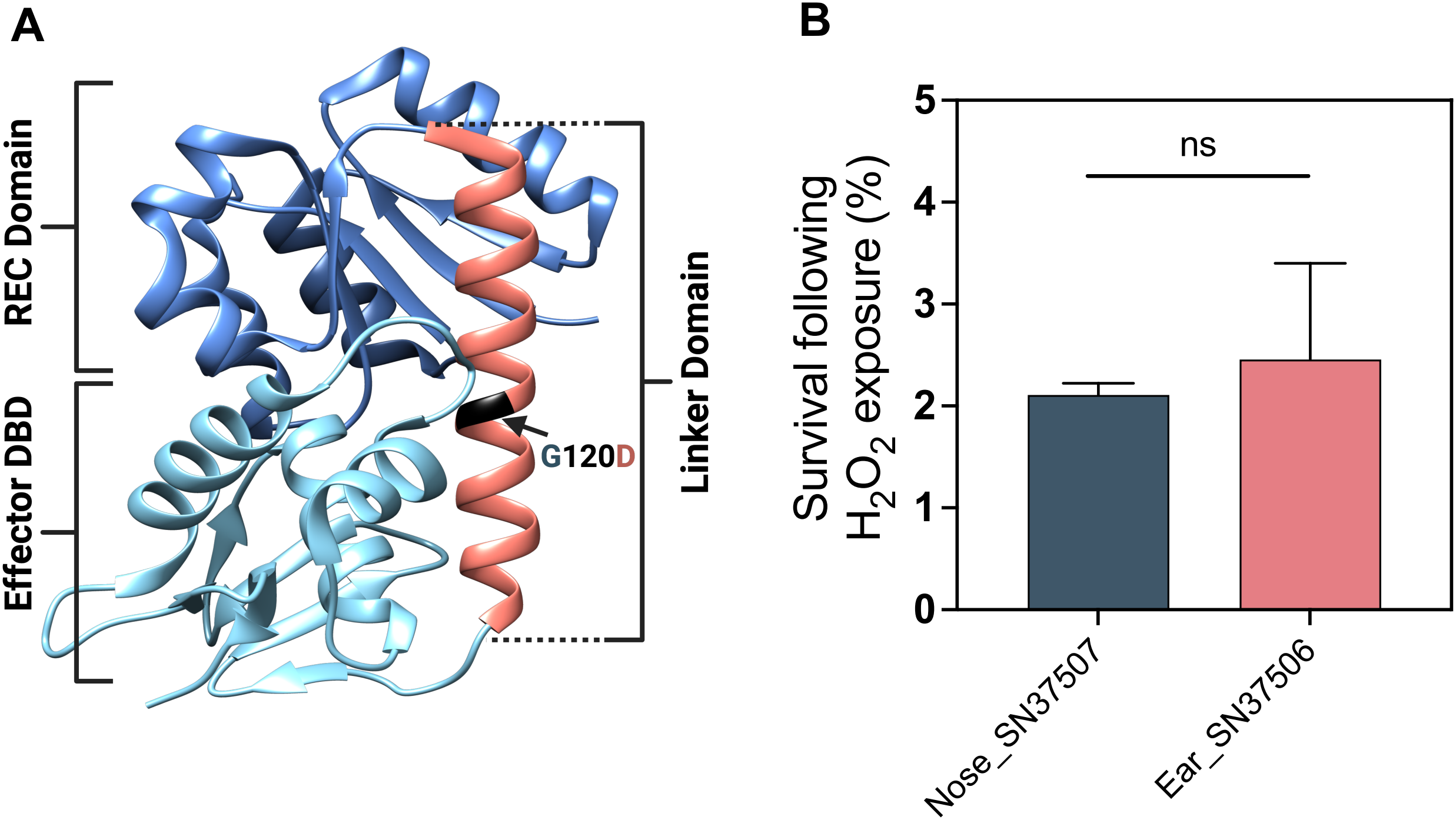
Patient-matched middle ear (Ear_SN37506) and nasopharyngeal (Nose_SN37507) isolates display comparable sensitivity to hydrogen peroxide. **(A)** depicts the protein structure of RitR (PDB ID: 5U8K). RitR (Repressor of iron transport Regulator) is a two-component-like orphan response regulator, highlighting three domains, an effector DNA binding domain, REC-like domain and linker domain coloured in light blue, dark blue and red respectively. Residue 120 that is altered from a glycine (G) to aspartic acid (D) residue, due to the G359A SNP in Ear_SN37506 is coloured in black. Aspartate is considered a moderate helix-destabilizer in the middle of an alpha-helix and G120 is a key weakening point of the linker domain, promoting unravelling during oxidation/RitR activation (*52*). Structure is adapted from (*52*) using ChimeraX (*69*) and Biorender. **(B)** illustrates the survival of Ear_SN37506 and Nose_SN37507 following 30 minutes of exposure to 20 mM hydrogen peroxide. Percent survival was calculated by dividing the CFU of cultures following H_2_O_2_ exposure by the CFU of the control well without H_2_O_2_. Data is representative of three independent experiments, with mean + SEM. Statistical significance was determined by unpaired student *t* test, where ns = not significant (*P* > 0.05).

**Figure 3.**
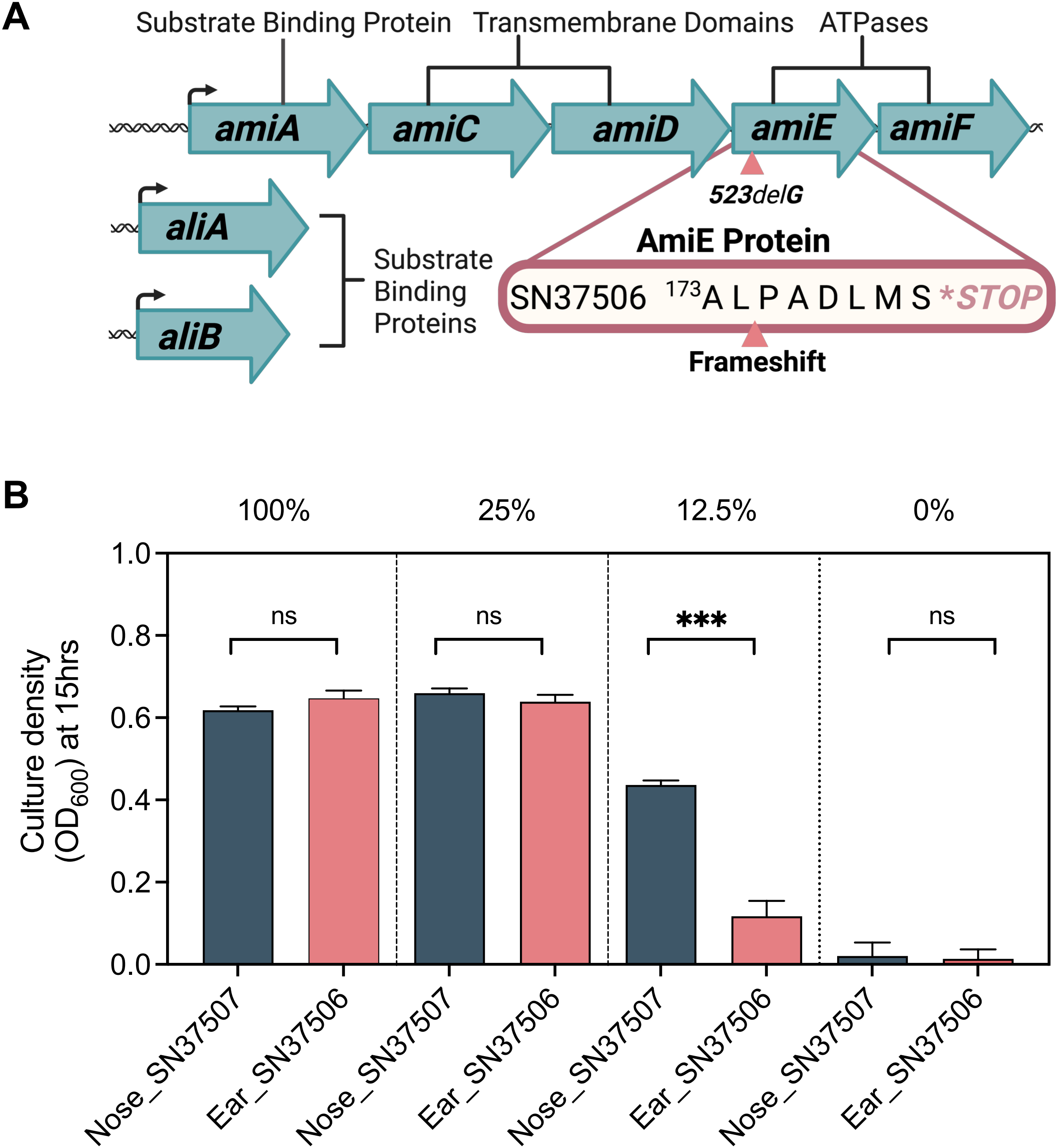
The Nose_SN37507 isolate displays greater tolerance to amino acid restriction compared with the Ear_SN37506 isolate. The genetic loci for the Ami-AliA/AliB oligopeptide uptake system with the single nucleotide deletion in *amiE* that introduces a frameshift at amino acid position 175/355 in Ear_SN37506 is presented in **(A)**. This truncation likely results in the reduced ability of Ear_SN37506 (red) to tolerate restricted amino acid availability **(B)**. Both Ear_SN37506 and Nose_SN37507 were cultured in CDM with varying proportions of all the amino acids typically included in the base media (100%, 25% or 12.5%, or 0%). The OD_600_ at 15 hrs is presented in **(B)** with assays performed in biological triplicate and shown as the mean + SD. Statistical significance was determined by unpaired student *t* test, where *** denotes *P* < 0.0001 and ns denotes *P* > 0.05.

**Table 2.**
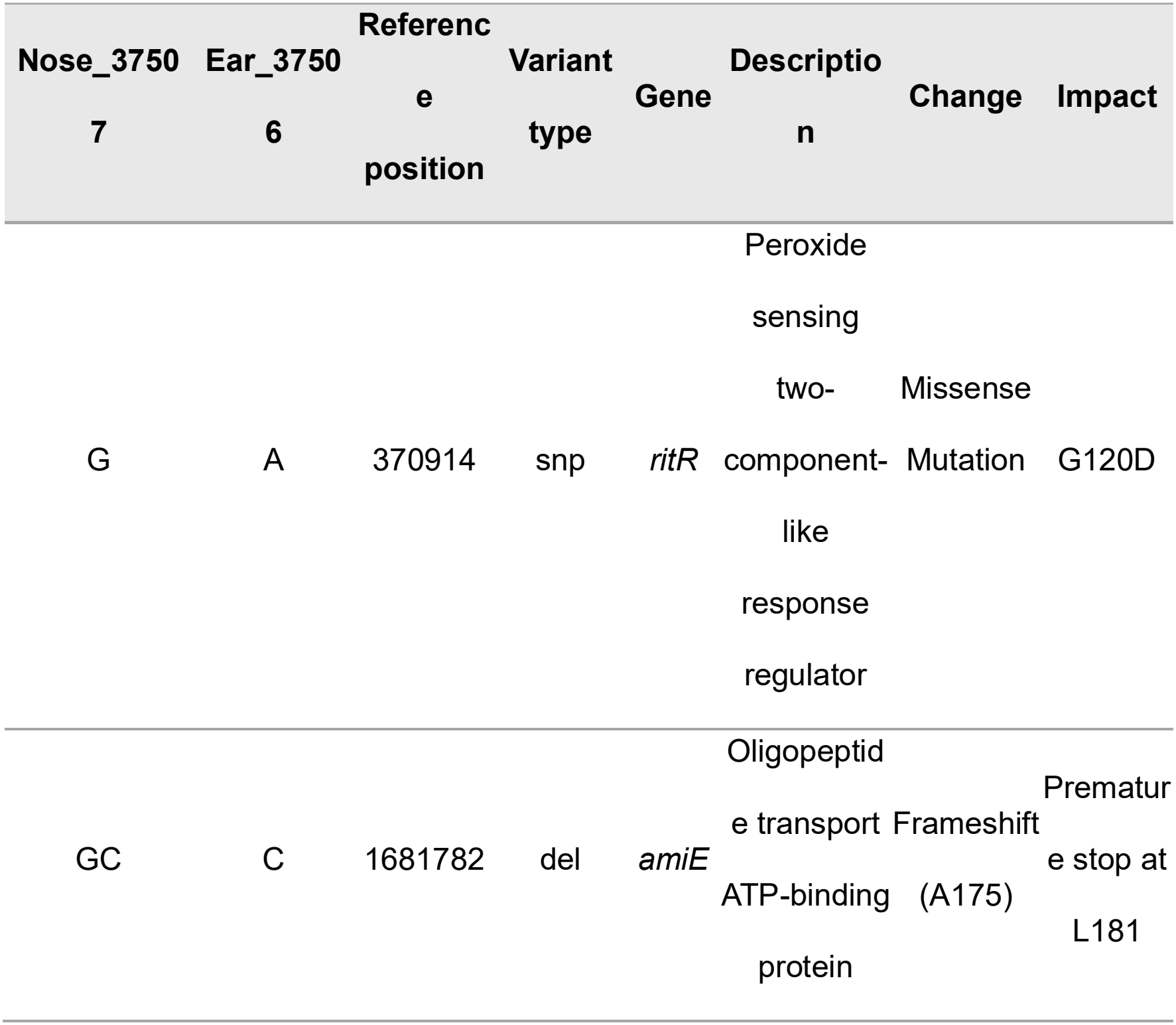
Summary of genomic variants identified between Ear_SN37506 and Nose_SN37507.

### The patient-matched nasopharyngeal and ear isolates, Nose_SN37507 and Ear_SN37506, display comparable tolerance to hydrogen peroxide-mediated oxidative stress

RitR (Repressor of iron transport Regulator) is a two-component-like orphan response regulator (*51*). It consists of three domains, an effector DNA binding domain, a REC-like domain and a linker domain (**Figure 2A**). The Ear_SN37506 G120D residue falls within the linker domain, with Glanville *et al.* 2018 suggesting that the position of Gly120 could provide a key weakening point, increasing unravelling of RitR during oxidation and activation of the protein (*52*). Most bacteria, including the pneumococcus are reliant on iron to perform crucial metabolic functions (*53*). However, when hydrogen peroxide (H_2_O_2_), a common host defence, is present, it can react with this iron and generate a hydroxyl radical (*51*). RitR restricts iron entry into the cell (*51*), reducing the formation of these damaging hydroxyl radicals when hydrogen peroxide is detected (*52*). To assess the functional impact of the G120D mutation in Ear_SN37506, strains were exposed to H_2_O_2_, and the viable bacteria remaining were determined by CFU count. This revealed no significant difference in hydrogen peroxide sensitivity between strains (**Figure 2B**). This suggests that the substitution of aspartic acid at residue 120 in Ear_SN37506 RitR does not significantly impact H_2_O_2_ tolerance under the conditions tested and is therefore unlikely to be the primary cause of the reduced pathogenesis of this strain.

### The Ear_SN37506 isolate displayed a reduced capacity to tolerate amino acid deprivation

AmiE is a component of the Ami-AliA/AliB ABC transporter system responsible for peptide import (*54*). This system also has suspected roles in sensing changes in environmental conditions (*55*) and components of this pathway have previously been linked to the capacity of pneumococcus to colonise the nasopharynx in animal models (*26*). To assess the impact of the putative loss-of-function in Ear_SN37506 AmiE, we cultured strains in CDM containing glucose and either no amino acids or varying proportions of a defined amino acid mixture (*30*) and compared bacterial growth at 15 hrs (**Figure 3B).** Both Ear_SN37506 and Nose_SN37507 tolerated reductions ≤25% in amino acids, with no significant impact on the absorbance at 15 hrs (**Figure 3B**). However, when supplemented with 12.5% of the standard amino acid concentrations, both strains displayed lower cell densities than under amino acid replete conditions (**Figure 3B**). The reduction was substantially greater for Ear_SN37506, which exhibited significantly lower optical density than Nose_SN37507 under the 12.5% amino acid condition (*P*=0.0001) (**Figure 3B**). The kinetic growth analyses are shown in **Supplementary Figure 5.** Together, these data indicate that the frameshift mutation in Ear_SN37506 likely compromises the function of this transporter.

### The Ear_SN37506 isolate displays an enhanced tolerance to inhibitory peptides

The Ami-AliA/AliB system has previously been linked to susceptibility to inhibitory peptides secreted by co-colonising bacteria (*27, 54*), with studies of deletion mutants (Δ*amiA,* Δ*aliA,* Δ*aliB,* and Δ*amiA/*Δ*aliA/*Δ*aliB*) demonstrating that these peptides can be imported into pneumococcus (*56*). We therefore investigated the response of these strains to the activity of inhibitory peptides known to be imported by the Ami-AliA/AliB transporter. Peptide ligands with specificity for AmiA (AKTIKITQTR) and AliB (AIQSEKARKHN) were synthesised, and the Ear_SN37506 and Nose_SN37507 isolates were exposed to a range of concentrations of these peptides for 2 hrs. Viable bacteria (CFU/mL) following 2 hr exposure were determined for each strain for the AmiA peptide (AKTIKITQTR) and AliB peptide (AIQSEKARKHN). The Nose_SN37507 strain displayed significantly lower viable cells when exposed to the AmiA-peptide at concentrations of 0.5 mg/mL, 1 mg/mL or 2 mg/mL (*P* < 0.0001) compared with buffer control-exposed samples (**Figure 4A**). In contrast, there was no significant difference in the viability of the Ear_SN37506 strain when exposed to the AmiA peptide at these same concentrations of the peptide compared with untreated (**Figure 4B**). These results were comparable when the bacteria were exposed to the AliB peptide, with significantly lower bacterial survival for the Nose_SN37507 strain upon exposure to the peptide compared with the mock-treated (**Figure 4C**), while the Ear_SN37506 strain was unaffected by peptide exposure (**Figure 4D**). Taken together, these data provide further evidence supporting the lack of functional activity of the Ami pathway in the Ear_SN37506 strain.

**Figure 4.**
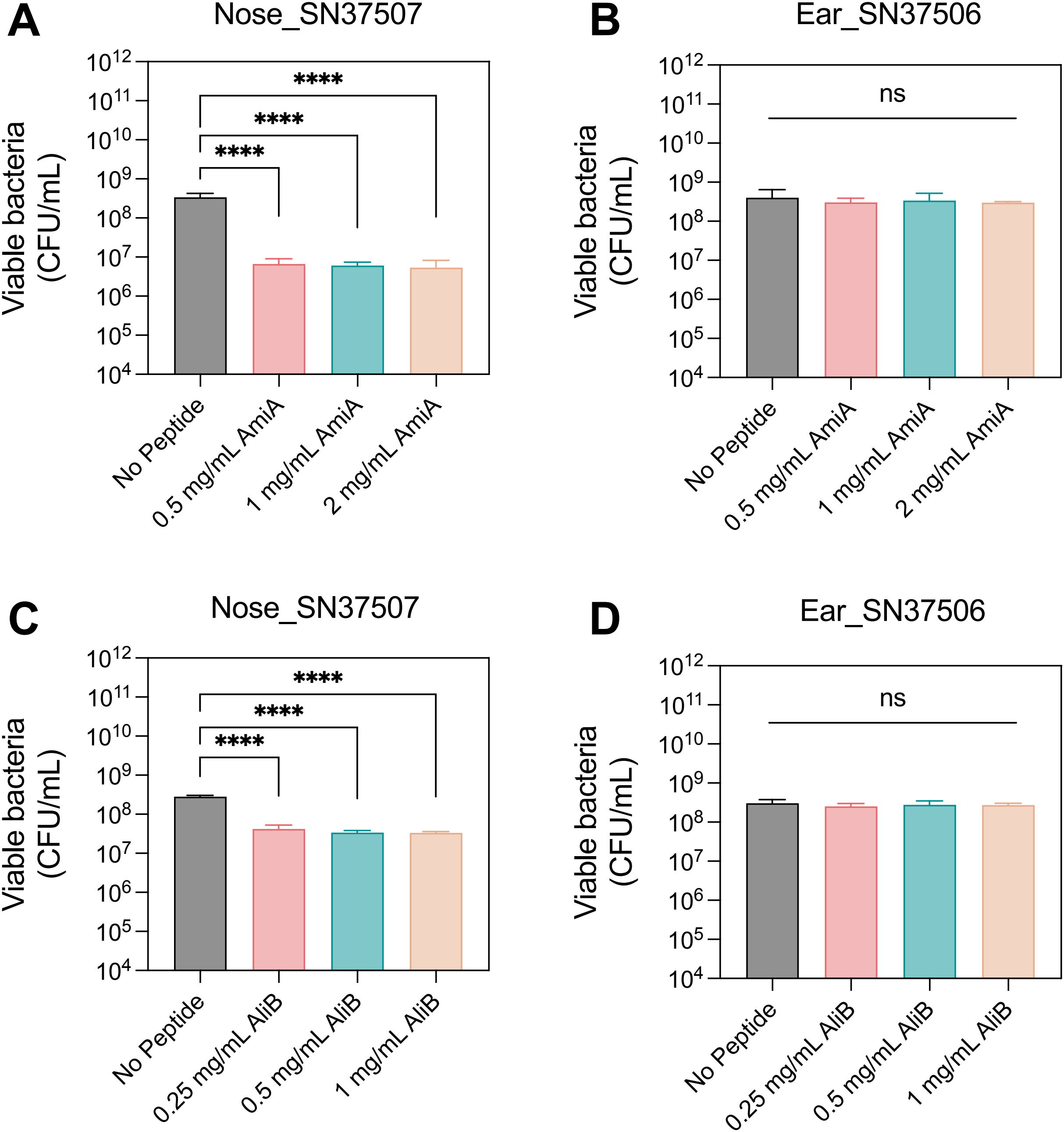
The Ear_SN37506 strain displays greater tolerance to AmiA and AliB synthetic inhibitory peptides. Lyophilized peptide ligands of AmiA (AKTIKITQTR) and AliB (AIQSEKARKHN) were synthesised with ≥95% purity by Genscript. Mid log cultures of Ear_SN37506 and Nose_SN37507 were exposed to a range of peptide concentrations for 2hrs. Prior to and following 2 hr exposure, viable bacteria (CFU/mL) were determined by serial dilution and CFU count. **(A)** Nose_SN37507 response to AmiA peptide, **(B)** Ear_SN37506 response to AmiA peptide, **(C)** Nose_SN37507 response to AliB peptide and **(D)** Ear_SN37506 response to AliB peptide. Statistical significance was determined by one-way ANOVA with comparisons relative to the no peptide controls, where *P <* 0.05 (*), < 0.01 (**), <0.001 (***), <0.0001 (****). Assays were performed in three independent repeats and presented as mean + SD.

### Co-infection differentially affects pathogenesis of the Ear_SN37506 and Nose_SN37507 pneumococcal isolates in mice

Co-colonising bacteria, such as *Haemophilus* and *Moraxella* species, have been predicted to produce inhibitory peptides similar to those previously reported to be imported via the Ami-AliA/AliB transporter and reduce pneumococcal growth (*27*). We therefore performed preliminary studies to assess whether the putative loss of AmiE function in the Ear_SN37506 strain was associated with different outcomes in the context of co-infection, and whether the Nose_SN37507 isolate was more susceptible to inhibition by competing bacterial species *in vivo* as a consequence of impaired inhibitory peptide tolerance. We first assessed the published sequence of the NTHi 86-028NP strain (*32*) for the presence of the previously reported ligands (*27*). We identified the AliB putative 30S ribosomal protein S11 (multispecies) ligand (sequence VMVKGPGPGREST (*27*)) in the NTHi 86-028NP strain *rpsK* gene (locus tag NTHI_RS04660) (*32*). As *M. catarrhalis* was isolated with Ear_SN37506 (**Table 1**), we also evaluated a published whole genome sequence of *M. catarrhalis* CCRI-195ME (*31*). The corresponding *M. catarrhalis* CCRI-195ME *rpsK* gene (locus tag MC195_00460) (*31*) possessed a region with significant similarity to the published peptide sequence, although it was not identical (sequence VLVKGPGPGRESA). The alignments are highlighted in **Supplementary Figure 6.** Here, we hypothesised that a loss of function of this pathway in Ear_SN37506 and the likely reduced uptake of inhibitory peptides may provide a competitive advantage against other bacterial species.

In order to study co-infection with pneumococci, we used an ampicillin-resistant derivative of *M. catarrhalis* CCRI-195ME (*M. catarrhalis* CCRI-195ME_AmpR) and a spectinomycin-resistant derivative of NTHi 86-028NP (NTHi 86-028NP_SpecR). We confirmed that the resistant strains displayed comparable growth kinetics to their respective parental strains *in vitro* for *M. catarrhalis* CCRI-195ME_AmpR (**Supplementary Figure 7A**) and NTHi 86-028NP_SpecR (**Supplementary Figure 7B**). We first assessed the impact of co-infection with *M. catarrhalis* strain CCRI-195ME_AmpR. The Ear_SN37506 and Nose_SN37507 pneumococcal strains were administered intranasally to mice combined with *M. catarrhalis* CCRI-195ME_AmpR (MCat). In these co-infection experiments, we reduced the pneumococcal inoculum 10-fold compared with our mono-infection study to approximately 1 × 10^6^ CFU to enable animals to reach the 24 hour experimental endpoint without developing significant clinical signs. Immediately before challenge, *S. pneumoniae* and MCat were combined to yield a 1:1 pneumococci to MCat ratio with approximately 1 × 10^6^ CFU each, or 1 × 10^6^ pneumococci alone in an equivalent medium, which were administered intranasally under anaesthetic. Bacterial numbers in the lungs for *S. pneumoniae* (**Figure 5A**) and MCat (**Figure 5B**) were enumerated at 24 hours post-challenge, as well as the nose, ears, brain and blood (**Supplementary Figure 8**). Lung burdens of Nose_SN37507 were unaffected by co-infection with MCat, with median pneumococcal burdens of approximately 1 × 10^7^ CFU/mL (**Figure 5A**). The burden of Ear_SN37506 was significantly lower than Nose_SN37507 (*P* < 0.0001) as was previously observed in the earlier mono-infection studies (**Figure 1C)**, with median burdens of approximately 9 × 10^3^ CFU/mL (**Figure 5A**). Interestingly, co-administration of MCat with the Ear_SN37506 strain was associated with significantly higher lung bacterial burdens (Two-way ANOVA, *P* = 0.0020), with a median pneumococcal burden of 2.5 × 10^6^ CFU/mL with MCat co-infection. We also evaluated the corresponding MCat bacterial numbers in the lungs, but these were below the limit of detection at this timepoint for both groups administered these bacteria (**Figure 5B**). Consistent with our earlier mono-infection findings, nasopharyngeal burdens were significantly lower in animals challenged with Ear_SN37506 than in those challenged with Nose_SN37507 (P = 0.0273; **Supplementary Figure 8A**). However, burdens did not differ significantly during co-infection with MCat between the pneumococcal strains (P = 0.9247). Unlike the findings in the lung, MCat co-infection did not significantly alter nasopharyngeal burdens of either strain relative to mono-infection.

**Figure 5.**
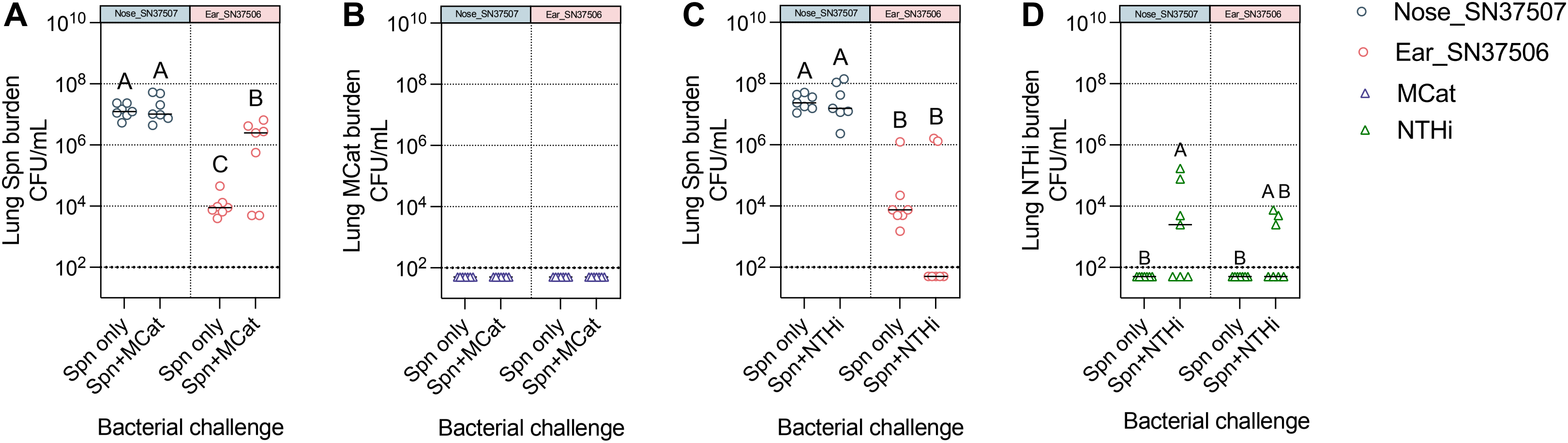
***Moraxella catarrhalis* and non-typeable *Haemophilus influenzae* co-infection differentially affects pathogenesis of the Ear_SN37506 and Nose_SN37507 pneumococcal isolates in the lungs of mice.** Groups of seven female Swiss mice were intranasally challenged under anaesthetic with ∼1×10^6^ CFU of either serotype 3 patient-matched clinical isolates (Ear_SN37506 and Nose_SN37507), mixed with either ∼1×10^6^ CFU *M. catarrhalis* CCRI-195ME_AmpR (MCat) (**A and B**), ∼1×10^6^ CFU Non-typeable *Haemophilus influenzae* (NTHi) 86-028NP_SpecR (**C and D**) or an equivalent volume of SB for Spn only groups. At 24 hrs post challenge, (**A and C**) pneumococci and (**B**) MCat or (**D**) NTHi were enumerated from the lungs. Nose_SN37507 and Ear_SN37506 are depicted as blue and pink circles, respectively, while the MCat is presented as a purple triangles and the NTHi as green triangles. The median from the groups of mice is presented as a line. The faint dotted line indicates the limit of detection (100 CFU/mL) and where no bacteria were recovered a value of 50% of the limit of detection was assigned (50 CFU/mL). Data was log-transformed and significance between groups was determined by a two-way ANOVA with multiple comparisons. Statistical significance is presented by compact letter display using GraphPad Prism 11. Groups sharing a letter (A, B, C) were not significantly different, while groups with different letters differed significantly (*P* < 0.05).

Given that we observed a lack of MCat in all niches collected at 24 hrs post challenge (**Figure 5B**, **Supplementary Figure 8)**, we next evaluated the impact of NTHi co-infection. Animals were intranasally challenged under anaesthetic with the same challenge doses as described above with or without the NTHi 86-028NP_SpecR strain. Bacterial burdens for both the pneumococcus and NTHi were assessed 24 hrs post challenge. Consistent with the earlier findings, we observed significantly lower Ear_SN37506 numbers compared with Nose_SN37507 in the lungs of mice (Two-way ANOVA *P* = 0.002; **Figure 5C**). There was no significant difference between the Nose_SN37507 or Ear_SN37506 strain lung bacterial burdens when administered with or without NTHi. Although co-infection with NTHi did not significantly alter Ear_SN37506 burdens overall, co-challenge with NTHi was associated with a reduced proportion of mice with detectable pneumococci in the lungs, with 7/7 during Ear_SN37506 mono-infection compared with 2/7 following NTHi co-infection, respectively (Fisher’s exact test, *P* = 0.0210). In contrast to MCat, viable NTHi remained detectable in the lungs at 24 hours post-challenge for approximately half of the animals (**Figure 5D**). Bacterial burdens were generally low or undetectable at other sites, with no significant co-infection-dependent effects observed (**Supplementary Figure 8**). Together, these preliminary findings suggest that MCat co-infection in mice may increase Ear_SN37506 burden in the lungs, while NTHi co-infection has little effect or modestly reduces its fitness. Neither MCat nor NTHi significantly altered Nose_SN37507 lung burdens, indicating that the effects of co-infection depended on the pneumococcal strain.

## DISCUSSION

During colonisation, the pneumococcus must acquire nutrients within the resource-limited host environment while competing with other co-colonising microbial species (*57*). The current study identified phenotypic and genetic differences between closely related serotype 3 pneumococcal isolates collected from the nasopharynx and middle ear fluid of the same patient with otitis media. Genomic comparison identified differences in RitR and AmiE between Nose_SN37507 and Ear_SN37506, as well as the presence of the temperate bacteriophage ϕOXC141 in Ear_SN37506. The isolates did not differ in hydrogen peroxide tolerance, providing no evidence that the RitR G120D substitution altered oxidative-stress resistance under the conditions tested. The presence of the ϕOXC141 prophage in the Ear_SN37506 isolate, but not Nose_SN37507 could reflect the presence of two closely related isolates pneumococcal variants differing in prophage carriage or within-host changes to the pneumococcal population. The latter may have arisen due to acquisition during nasopharyngeal colonisation or following ascension to the middle ear. Alternatively, ϕOXC141 may have been sporadically lost from the nasopharyngeal isolate. The precise mechanisms of acquisition or loss are not clear, and additional potential polar impacts of this feature are not fully defined ϕOXC141 has been associated with altered competence in serotype 3 pneumococci due to the location of its insertion (*42*), but its contribution to virulence remains unclear. We therefore focused on the predicted AmiE truncation as a potential explanation for the observed nutrient-dependent phenotype of Ear_SN37506.

Pneumococci are auxotrophic for several amino acids and depend on multiple uptake systems to meet their nutritional requirements. In addition to free amino acid transporters, the Ami-AliA/AliB system imports oligopeptides that can serve as amino acid sources and contribute to environmental sensing and nasopharyngeal colonisation (*24, 26, 55*). Peptides bound by AmiA, AliA or AliB can be transported through the AmiC-AmiD membrane complex using energy supplied by the AmiE and AmiF ATPases. The premature stop codon in *amiE* is therefore predicted to impair transporter activity, potentially restricting peptide acquisition and attenuating fitness when free amino acids are limited. Consistent with this, the Ear_SN37506 isolate exhibited a marked growth defect during amino acid restriction. Whether the premature stop codon affects AmiE function alone or also exerts a polar effect on downstream *amiF* expression remains unknown. Although peptide transport was not measured directly, the impaired growth of Ear_SN37506 under amino acid limitation and its reduced susceptibility to Ami-associated inhibitory peptides are both consistent with altered transporter activity.

In addition to nutrient acquisition, the Ami-AliA/AliB system may mediate pneumococcal responses to peptides derived from neighbouring bacteria. Nasher *et al.* (2018) identified AmiA, AliA and AliB ligands corresponding to ribosomal protein sequences from several bacterial genera, including *Moraxella*, *Haemophilus* and *Klebsiella* (*27, 56*). Different ligands produced different phenotypes, with AmiA- and AliA-associated peptides linked with reduced pneumococcal growth and capsule size, and increased biofilm formation, while an AliB-associated ligand increased growth and chain length. All three reduced transformation efficiency, indicating that peptide sensing can influence pneumococcal lifestyle beyond nutrient acquisition (*56*). Building on these findings, Lux *et al.* (2022) detected related AmiA, AliA and AliB ligands in the secretome of *K. pneumoniae* and showed that selected AmiA and AliA binding peptides inhibited the growth of diverse pneumococcal isolates (*54*). Responses were strain dependent and were associated in some isolates with natural variation in AmiA, including a predicted binding site substitution or premature truncation. These data are consistent with our findings that susceptibility to inhibitory peptides *in vitro* is strain dependent and can be influenced by the presence of variants in genes encoding components of the Ami-AliA/AliB system.

However, a key limitation of the former (*54*) and our study is the absence of gene swap mutants to determine the role of the natural variants identified in Ami-AliA/AliB function. Ear_SN37506 and Nose_SN37507 differ in both AmiE and RitR protein sequences, preventing either variant from being assigned as the cause of attenuation. The repair of *amiE* in Ear_SN37506 and introduction of the truncated allele into Nose_SN37507 would be required to establish direct effects. These experiments were restricted in the present study by the low transformation efficiency of the serotype 3 isolates, particularly for Ear_SN37506, which harbours the ϕOXC141 prophage. Nevertheless, the repeated identification of natural loss-of-function variants in the Ami-AliA/AliB system may warrant further investigation in a larger genomic dataset to assess if similar mutations have emerged repeatedly. Interestingly, some of the peptide inhibitors of the Ami-AliA/AliB transporter are currently being explored as potential therapeutics against pneumococci, and the present study provides further insight into potential loss-of-function mutations that may escape eventual treatment with such a synthetic peptide approach (*58*).

In our study, the enhanced susceptibility of the Nose_SN37507 isolate to the purified peptides did not translate into improved fitness during our preliminary analyses of bacterial co-infection. This may reflect the high pneumococcal burdens of this strain observed in the lungs, which may have obscured any modest inhibitory effects by this timepoint. Future studies at a lower pneumococcal inoculum, different timepoints, or using alternative Ami-competent strains could help distinguish this possibility and identify potential inhibitory activity. Alternatively, inhibitory peptide production or release may have been insufficient to produce a detectable effect on this strain in this model, potentially a result of the limited persistence of NTHi and, particularly, MCat in murine lungs. Interestingly, MCat was associated with increased Ear_SN37506 lung burdens, while NTHi co-challenge produced similar overall burdens to mono-infection, although our data indicate there may be a potential reduction as there were fewer animals with detectable Ear_SN37506 after NTHi co-challenge. These findings suggest that the fitness of this AmiE-truncated isolate may depend on the co-infecting species and potentially its viability or persistence. Although viable MCat were undetectable at 24 hours, early interactions, nutrient release during clearance or changes to the host environment may have partially alleviated the fitness deficit of this isolate (*59, 60*). An important limitation of these studies is the possibility that the observed increase in Ear_SN37506 lung burdens is driven by an increased availability of MCat-associated amino acids that may compensate for the fitness defect of this strain imparted by the *amiE* truncation, confounding our interpretations of any peptide resistance. Conversely, NTHi may have restricted the establishment or persistence of Ear_SN37506 through greater competition for resources or by enhancing host-mediated clearance. It is important to note that although related peptide sequences occur in proteins from some *Haemophilus* and *Moraxella* strains, their release, availability and inhibitory activity have not been demonstrated under the conditions examined here *in vivo* (*61*). In particular, the relative activity of the specific MCat peptide identified in this strain warrants further investigation. Therefore, the precise mechanisms and complexity underlying these interactions remain unclear and further studies to repeat and dissect these responses are required as these data do not necessarily establish a competitive advantage attributable to AmiE loss *in vivo* with MCat. The most pronounced fitness defects observed repeatedly associated with the Ear_SN37506 strain compared with the Nose_SN37507 isolate. The assessment at a single timepoint limits potential kinetic impacts of these interactions, including the role in establishment, replication and clearance of pneumococci. Another key limitation is that the model involving simultaneous co-challenge in the mouse lung does not reproduce the sequential acquisition and prolonged interactions of human carriage or middle ear infection. Further studies exploring the potential competitive interactions of Ear_SN37506 and Nose_SN37507, or isogenic mutant strains, with *M. catarrhalis* and *H. influenzae,* ideally in kinetic models of infection that can effectively induce middle ear infection dynamics, such as appropriate murine or chinchilla otitis media models (*62, 63*), may provide further insight into any potential benefits for strains harbouring an *amiE* defect in this environment.

The requirement for Ami-AliA/AliB-mediated oligopeptide transport may also vary between niches as the pneumococcus encounters distinct and dynamic nutritional environments in the host environment. Metabolomic studies have identified distinct amino acid and metabolite profiles among middle ear effusion, nasopharyngeal and lung samples, which can vary with patient age but also over the course of infection (*64–66*). However, an important consideration is that these studies do not distinguish between freely available amino acids available for uptake via transporters such as LivJHMGF, or those that are incorporated into peptides requiring uptake by the Ami-AliA/AliB transporter. The reduced fitness of Ear_SN37506 across several host sites is consistent with impaired nutrient acquisition. However, whether peptide or amino acid availability is directly responsible for the attenuation of Ear_SN37506 across all of these tissues remains unclear, as initial impairments in colonisation at an earlier stage of infection may influence the rate of dissemination of pneumococci to deeper tissues.

A role for the Ami-AliA/AliB transporter in nasopharyngeal fitness is supported by previous studies of the serotype 2 strain D39. Individual deletion of *amiA*, *aliA* or *aliB* reduced nasal colonisation in mice, indicating that peptide acquisition contributes to pneumococcal fitness in the nasopharyngeal environment (*26*). However, unlike Ear_SN37506, these substrate binding protein mutants in the D39 strain were not attenuated during invasive disease (*26, 67*). This difference could be due to the pneumococcal strain background. Alternatively, this may be a consequence of the transporter component affected, as the overlapping substrate specificity of AmiA, AliA and AliB may allow compensation by other substrate binding proteins, while impaired AmiE activity has the potential to affect transport by all three substrate binding proteins. Interestingly, the chemokine CXCL10 has previously been reported to exhibit direct antimicrobial activity against *S. pneumoniae* (*68*). Bruce *et al.* (2018) identified that disruption of the Ami-AliA/AliB transporter increased resistance to CXCL10-mediated antimicrobial activity. Whilst the direct mechanisms explaining how the absence of Ami-AliA/AliB transporter imparts CXCL10 resistance remain to be determined (*68*), these findings raise the possibility that AmiE deficiency in Ear_SN37506 may alter the susceptibility of this strain to CXCL10, potentially contributing to its ability to cause disease that may warrant further investigation.

Overall, Ear_SN37506 exhibited impaired growth during amino acid limitation, reduced susceptibility to inhibitory peptides and lower fitness across several host niches. These phenotypes are consistent with altered Ami-AliA/AliB transporter function, although the specific contribution of the AmiE truncation remains to be established. The observed differences in the Ear_SN37506 isolate fitness in the lung during NTHi and MCat co-infection indicates that the dynamics may be distinct in the host environment. Nevertheless, these findings implicate natural variation in *amiE* as a potential contributor to differences in pneumococcal nutrient acquisition and highlight potential relationships between nutrient uptake and interspecies interactions, providing a foundation for further studies directly examining AmiE function during polymicrobial otitis media.

## DATA AVAILABILITY

Genome sequences have been deposited under NCBI Bioproject PRJNA1521554 with accession numbers JCDKCS000000000 and JCDKCT000000000, for strains SN37507 and SN37506 respectively. Sequencing has been deposited into the NCBI Sequencing Read Archive, with accession numbers SRR41611774 (Illumina_SN37506), SRR41611772 (Nanopore_SN37506), SRR41611773 (Illumina_SN37507) and SRR41611771 (Nanopore_SN37507).

## ACKNOWLEDGEMENTS

We thank Dr Stephen Kidd for providing the wild-type non-typeable *Haemophilus influenzae* strain and Dr Terrence Stull and Dr Paul Whitby for providing the wild-type *Moraxella catarrhalis* strain used in this study.

## AUTHOR CONTRIBUTIONS

Conceptualisation: E.B.B., K. P. W; Methodology: K.P.W., E.B.B., A.E.S.; Formal analysis: K.P.W., E.B.B., A.E.S.; Resources: M.v.d.L., J.C.P.; Investigation: K.P.W., E.B.B., C. R. G., J. W. R. B., R. W. L. C., K.T.M.; Data curation: K.P.W., E.B.B.; Writing – original draft: K.P.W.; Writing – review & editing: K.P.W., E.B.B. A.E.S., C. R. G., J. W. R. B., R. W. Y. C., K. T. M., M.v.d.L. J.C.P.; Funding acquisition: J.C.P.; Supervision: E.B.B., A.E.S; Project administration: E.B.B.; All authors reviewed and approved the manuscript.

